# Characterizing the dynamics of an intrinsically disordered protein by NMR: the case of the proline rich C-terminal tail of ErbB2

**DOI:** 10.64898/2026.12.07.771889

**Authors:** Louise Pinet, Leonardo Bartkevihi Di Piero, Carine van Heijenoort

**Author notes:** Corresponding author(s). E-mail(s); Contributing authors. These authors contributed equally to this work (Louise Pinet, Leonardo Bartkevihi Di Piero).

## Abstract

NMR has proven to be the best technique for atomic-resolution study of disordered regions. It allows for both structural and dynamic description of such proteins, in conditions that are relatively close to physiological compared to other in vitro methods. In this chapter, we report material and methods for the various steps of a standard NMR study of an intrinsically disordered protein or protein fragment, with an emphasis on the specific characteristics resulting from disorder, from protein production and preparation of the NMR samples, the setup of NMR experiments, to the construction of the conformational ensembles compatible with experimental data. We take as a use case the long intrinsically disordered, proline rich, C-terminal domain of a tyrosine kinase receptor in its non phosphorylated form.

## 1 Introduction

Intrinsically disordered proteins (IDPs) and intrinsically disordered regions (IDRs) within otherwise folded proteins make up a substantial fraction of the eukaryotic proteome. Unlike the classical structure–function paradigm, these segments do not adopt a single, well-defined three-dimensional structure in their native state; instead, they explore a heterogeneous and dynamic ensemble of rapidly interconverting conformers. This lack of structural order does not imply a lack of function — quite the opposite. The efficient sampling of a vast and heterogeneous conformational space gives IDPs enormous potential to interact with and control multiple binding partners simultaneously, and this structural plasticity and adaptability are thought to allow IDPs to engage efficiently in weak regulatory networks, such as signaling processes. It is important to note that proteins are not either ordered or disordered but rather can adopt a so called “continuum of disorder” with variable lengths of intrinsically disordered regions (IDRs) and different levels of flexibility/residual secondary or tertiary structure in these regions [12]. This level of disorder can evolve a lot along the lifecycle of a protein; it can be controlled by PTMs, occurring largely in highly disordered accessible regions, variable physicochemical cellular environment, and/or through interaction with partners.

The challenge in structural biology for the characterization of such proteins is then to gain insight into their ensemble of possible conformers and their interconversion processes from experimental methods, which usually provide data representing an average over an infinite number of states. From the structural point of view, the goal is to measure data specific of partially structured elements (transient secondary structures, transient long range contacts, etc.) that are usually key functional element along the sequence, and to select from an unconstrained model ensemble enough structures to recapitulate the level of disorder and order evidenced by the experimental data. Typically, the amount of partially formed secondary structures (potential Molecular Recognition Features MoRFs) and long-range contacts (intramolecular interactions) can regulate the accessibility of different regions of the protein and be critical for intermolecular and intramolecular interactions linked to biological functions. The lifetime of the structured elements is also critical for function, and a second aspect of structural biology of IDPs is to describe the different timescales of interconversion between these structures, the local dynamics of each of them, and to link these dynamic features to the timescale of biologically-relevant events.

NMR has proven to be the best technique for atomic-resolution study of disordered regions. It allows for both structural and dynamic description of such proteins, in conditions that are relatively close to physiological compared to other in vitro methods (see for review [3]). Contrary to many other techniques, flexibility is rather favorable in NMR (if the dynamics is fast enough) as it enhances signal-to-noise ratio thanks to favorable nuclear spins relaxation properties for an IDP compared to a globular protein of the same size. Although NMR remain a low sensitivity technique, requiring high quantity of proteins of the order of the mg, it is less critical for IDPs than for globular proteins. Besides this advantages compared to globular proteins, NMR for the analysis of disordered proteins requires some specific considerations and presents specific challenges. High purity is particularly important for IDPs since they are more accessible to proteases and can be degraded rather fast. On the point of view of NMR spectroscopy, IDPs exhibit some specific issues. The first one is the poor spectral dispersion of proton signals (and especially amide protons) that all experience a similar environment, dominated by the interaction (and chemical exchange) with the solvent. This phenomenon is increased by poor sequence diversity commonly encountered in disordered proteins, that can be overcome by specific labeling strategies and specific NMR experiments [35]. The higher resolution brought by (ultra) high fields is typically instrumental for IDPs studies. High accessibility to solvent also is an issue, leading to exchange rate of labile proton with water in the intermediate/fast exchange regime, and thus line broadening/extinction of the signal. Using low pH and low temperature conditions enable to slow it down, with the risk to get further from physiological conditions. More generally, internal motions or intermolecular interactions in the millisecond time scale can lead to troublesome line broadening. This feature is more commonly encountered in (pre)molten globules than in random coils. In these cases, adapting the experimental conditions and the magnetic field can be useful to fall back into the fast or slow exchange regime.

The last issue that is common to many IDPs for NMR studies is the high occurrence of prolines. Many routine protein-NMR experiments, starting with the ^1^ *H* −^15^ *N* HSQC, are backbone amide-proton based. Prolines, missing those amide protons, lead to missing information along the protein sequence. This is particularly troublesome for sequential assignment, and specific NMR sequences and proton-less experiments need to be implemented to fill the gaps and assign proline-rich regions [28].

In this review, we provide practical information on the set-up for the basic analysis of the dynamics of intrinsically disordered proteins or protein fragments by NMR, from the production of the fragment up to the NMR data analysis. The purpose is not here to give all the details about how to launch and analyze NMR experiments for protein structural studies, but rather to highlight the specificity resulting from the disordered nature of the protein chain. We will for that take as a use case the C-terminal tail of the receptor tyrosine kinase ErbB2, a 280 residue long, proline rich, highly disordered fragment whose phosphorylation state of tyrosines is key in cellular signaling processes [23, 24].

## 2 MATERIALS

In this section, we detail materials and instruments required for the set up and optimization of protein production, purification, NMR samples, and NMR methods. For NMR, it is worth noting that ultra high field NMR spectrometers, that can be instrumental for the NMR study of IDPs, can be accessed via National and European infrastructures such as the national research infrastructures Infranalytics (https://infranalytics.fr) or FRISBI (https://frisbi.eu) in France, or the Instruct-ERIC pan-European distributed research infrastructure (https://instruct-eric.org).

We assume the lab has, at all times, 2 and 1.5 mL eppendorf tubes, glass bottles, 15 and 50 mL falcon tubes, micropipettes of volumes ranging from 1 *μ*L to 1 mL with appropriate pipette tips, graduated pipettes of volumes ranging from 5 to 50 mL. All steps must be performed with the appropriate personal protective equipment, namely lab coat, lab gloves and safety googles.

### 2.1 Protein design, production and purification

For all these steps, you will need a stock of SDS-PAGE gels of the appropriate percentage for the size of your protein, with approriate protein ladder and loading buffer.

#### 2.1.1 Protein design

It is considered here that the plasmid containing the protein of interest is available.

#### 2.1.2 Transformation and pre-culture in E.coli

The protocol described here aims at purifying the IDP in high (mg) quantity and purity, isotopically labeled for NMR. For that, the best expression system is bacteria (see Note 1).

1. LB/agar plates containing 30 *μ*g/mL kanamycin
2. Chemically competent BL21 Star (DE3) *E. coli* cells
3. A few *μ*L of the plasmid containing the IDP of interest (concentration 50 to 500 ng/*μ*L)
4. Ice
5. Water bath at 42 ^◦^C
6. 250 µL sterile SOC medium
7. Incubator at 37 ^◦^C with and without shaking
8. 50 mL of sterile 2xYT medium
9. 200 or 250 mL sterile cell culture Erlenmeyer flask with cap
10. Inoculation loop
11. Bensen burner or sterile hood

#### 2.1.3 Culture and protein expression

1. Preculture from the previous step
2. Centrifuge with appropriate rotor for 50 mL falcon tubes
3. 2.5 to 3 L sterile cell culture Erlenmeyer flasks with cap
4. Centrifuge with appropriate rotor for 1 L bottles and 1 L bottles
5. 1 L sterile M9 culture medium (see table 1)
6. UV-visible standard spectrophotometer
7. Shaking incubator at 37 ^◦^C
8. 1 M stock (stored at –20 or −80 ^◦^C) of Isopropyl-thio-*β*-D-galactopyranoside (IPTG)
9. Optional (if the pellet is not used right away for purification): liquid nitrogen and −80 ^◦^C lab freezer.

**Table 1.** M9 medium recipe.

| Component | Final concentration | Comment |
|---|---|---|
| Na<sub>2</sub>HPO<sub>4</sub> | 45 mM | can be autoclaved in advance |
| KH<sub>2</sub>PO<sub>4</sub> | 22 mM | can be autoclaved in advance |
| NaCl | 8.5 mM (0.5 g/L) | can be autoclaved in advance |
| <sup>15</sup>NH<sub>4</sub>Cl | 18.5 mM (1 g/L) | can be autoclaved in advance |
| MgSO<sub>4</sub> | 2 mM | added fresh |
| CaCl<sub>2</sub> | 10 µM | added fresh |
| <sup>13</sup>C glucose | 3 g/L | added fresh |
| kanamycin | 30 µg/mL | added fresh |
| GibcoTM MEM Vitamin Solution 100X | 10 mL/L | optional, added fresh |
| oligoelements 100X stock | 10 mL/L | optional, added fresh |
| Oligoelement | Concentration in 100X stock |  |
| EDTA | 17.1 mM |  |
| CaCl<sub>2</sub> | 40.8 mM |  |
| CuSO<sub>4</sub> | 17.6 mM |  |
| MnCl<sub>2</sub> | 6 mM |  |
| H<sub>3</sub>BO<sub>3</sub> | 0.323 mM |  |
| ZnSO<sub>4</sub> | 2.345 mM |  |
| FeSO<sub>4</sub> | 21.6 mM |  |
| ascorbic acid | 1.1 mM |  |

#### 2.1.4 Purification

General

1. FPLC system such as an ÄKTA^TM^ system (Cytiva) with the possibility to create elution gradients (see Note 2).
2. Filtered and degased buffers described in table 2. Buffer A, the lysis buffer and buffer B are relatively universal, while the MES buffer is the one used as the final NMR buffer for CtErbB2, and therefore can be changed according to your protein-specific needs.
3. Ice

**Table 2.**
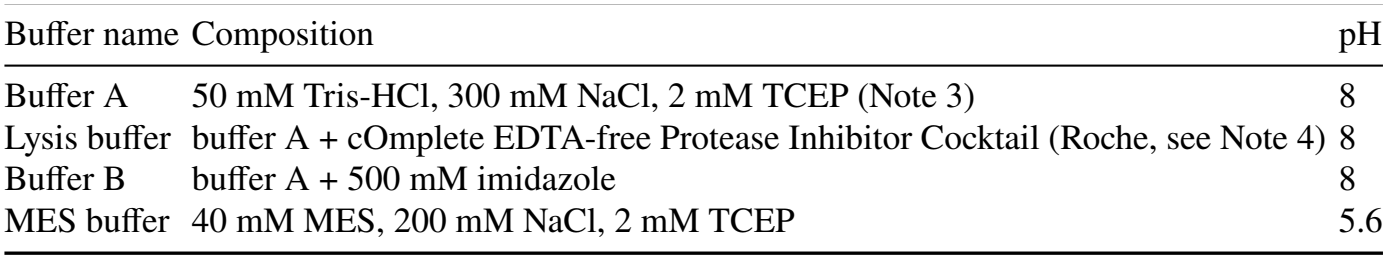
Buffer composition for CtErbB2 purification.

| Buffer name | Composition | pH |
|---|---|---|
| Buffer A | 50 mM Tris-HCl, 300 mM NaCl, 2 mM TCEP (Note 3) | 8 |
| Lysis buffer | buffer A + cOmplete EDTA-free Protease Inhibitor Cocktail (Roche, see Note 4) | 8 |
| Buffer B | buffer A + 500 mM imidazole | 8 |
| MES buffer | 40 mM MES, 200 mM NaCl, 2 mM TCEP | 5.6 |

Cell lysis

1. Optional: vortex, to help thaw and resuspend the pellet
2. Cell disruption system (Constant Systems Ltd.)
3. Ultracentrifuge
4. 0.22 *μ*m syringe filter
5. 50 mL syringe

IMAC crude purification

1. 5mL HisTrap FF crude column (GE Healthcare Life Sciences)

TEV cleavage and removal

1. Protein ultrafiltration concentrator of the appropriate cutoff to retain your protein of interest
2. Centrifuge that accommodates your concentrator and cools down to at least 10 ^◦^C
3. Histidine-tagged TEV (Tobacco Etc Virus) protease
4. Platform rocker
5. 4 ^◦^C cabinet or cold room
6. A few mL of Ni-NTA resin (for example HisPur^TM^, Thermo Scientific)

SEC final purification

1. Protein ultrafiltration concentrators of the appropriate cutoff to retain your protein of interest
2. Size exclusion chromatography (SEC) column with the appropriate specifications for your protein sample. For CtErbB2 we used a Superdex-75 column (GE Healthcare Life Sciences).
3. Optional for boiling: a block heater that goes up to 95 ^◦^C.

### 2.2 NMR sample

1. Appropriate buffers, depending on the stability of your protein of interest (see methods 3.1.4 for more insight into the buffer choice). For CtErbB2 we chose a MES buffer described in table 2.
2. 3 mm NMR tubes (see Note 5)

### 2.3 NMR experiments

1. NMR spectrometers: Experiments were primarily conducted at three different spectrometers, each equipped with a TCI cryoprobe (^1^H, ^13^C, ^15^N, ^2^H) and z-axis pulsed field gradients: a Bruker Avance III 950 MHz spectrometer (22.3 T), a Bruker Avance III 800 MHz spectrometer (18.8 T), and a Bruker Avance I 600 MHz spectrometer (14.1 T).
2. NMR pulse sequences: NMR pulse sequences are either those from the bruker suite, or those from the NMRlib 2.0 package [6], a TopSpin python extension that facilitates the calibration of ^15^N and ^13^C pulse lengths and the calculation of shaped pulse parameters (pulse length, power level, and frequency offsets), essential for running these experiments. NMRlib 2.0 is freely available to academic users, regularly updated, and the latest version can be obtained from the IBS (Institut de Biologie Structurale, Grenoble) website (https://www.ibs.fr/en/communication-outreach/scientific-output/software/nmrlib-2-0-ibs-pulse-sequence-tools-for-bruker-spectrometers).
3. Regarding data processing, different successive versions of Topspin (from 3.2 to 3.7, Bruker) or NMRPipe [5] were employed, and data were analyzed using CcpNmr Analysis version 2 [37].

## 3 METHODS

### 3.1 Production of a pure, concentrated, uniformally ^15^N, ^13^C-labeled sample

#### 3.1.1 Choosing the plasmid, construct and tags

As for folded proteins, bacterial expression systems are the best suited to obtain large quantities of protein for NMR studies in a short amount of time. It is to be noted that to obtain post-translationally modified proteins, other systems may be necessary, but this is beyond the scope of this methods paper.

Intrinsically disordered proteins (IDPs) are often subject to solubility and degradation problems during their expression and/or purification. Therefore, purification tags need to be chosen carefully. In some cases, placing the purification tag at the C-terminus can be advantageous, to retain only constructs that have been fully expressed (when there are repeated sequences for example) and not degraded (when proteases are active before the end of the purification). Even though tags do not risk interfering with protein folding in the case of IDPs, the risk is still present that they modify their binding properties. It is therefore recommended to insert a protease cleavage site between the tag and the protein of interest. In the case of CtErbB2, the tag has been placed classically at the N-terminus, and consists of a His6 tag followed by a lipoyl domain. The lipoyl domain, a 12 kDa domain from *B. stearothermophilus E2p*, although not widely used, is useful for acidic IDPs. Since it is acidic itself (pI=4.53), it prevents aggregation through electrostatic repulsion. Its bulkiness is also likely to partially prevent protease degradation. The His6 is simply added to facilitate purification using IMAC columns. We have found this double-tag to give good yields, easy purification and little degradation for CtErbB2. It is followed by a TEV cleavage site, that after cleavage leaves a GSHM sequence N-terminally fused to the protein of interest. Following this tag, the gene coding for CtErbB2 was inserted in a YP304 vector which contains a gene conferring resistance to the antibiotic kanamycin. The CtErbB2 construct was defined as the part C-terminal to the tyrosine kinase as defined in Uniprot entry P04626, giving a construct comprising residues 988 to 1255.

Cloning was done using a standard restriction enzyme-based protocol that will not be described here, and the mutants (Q161A for assignment, S to C and C to S mutants for PRE experiments) were generated using the QuickChange II XL kit (Agilent Technologies) followed by amplification and purification of the plasmid using the NucleoBond R Xtra Midi kit (Macherey-Nagel). Sequencing was performed by Eurofins Genomics.

#### 3.1.2 Expression of the labeled protein

In all the plates, precultures or cultures, selective pressure was ensured by the addition of 30 µg/mL kanamycin to the media. Compared to classical recombinant protein expression, specific isotopic labeling is needed for NMR. We therefore replace the common rich culture medium by a minimum medium (M9) supplemented with single nitrogen (ammonium chloride) and carbon (glucose) sources that contain only the required ^15^N and ^13^C isotopes, respectively. These isotopes are NMR active and have a spin *I* = 1/2, which is best for high-resolution NMR.

SDS-PAGE gels should be run regularly throughout the protein production process (see Note 6).

Transformation

1. Thaw 50 µL of chemically competent BL21 Star (DE3) *E. coli* cells on ice for 20 to 30 min.
2. Add 1 µL of DNA (concentration 50 to 500 ng/µL) to the cells, swirl gently
3. Keep on ice for another 20 to 30 min.
4. Heat shock: place the tube in a 42 ^◦^C water bath for 45 s
5. Cool on ice for 2 min
6. Add 250 µL of SOC medium
7. Incubate the cells for 1h at 37 ^◦^C with shaking at 200 rpm
8. Plate 50 µL of cells per agar plate and incubate overnight at 37 ^◦^C

Unlabeled preculture and preparation of the M9 minimum medium

1. The next day, add one colony from the plate to 50 mL of 2xYT medium and incubate overnight (37 ^◦^C, 200 rpm) as a preculture.
2. In the meantime, prepare the M9 medium according to the recipe given in table 1, adjusting pH to 7.4 before autoclaving. Some components, of which kanamycin importantly, must be added fresh, after autoclaving. Our M9 recipe includes vitamins and oligoelements, which are not strictly necessary but boost cell growth.

Labeled culture

1. The next day, centrifuge the 2xYT preculture at 1200 g for 20 min
2. Add ^15^NH_4_Cl, ^13^C glucose and kanamycin to the M9 medium and resuspend the pellet from the previous step in 1 L M9 culture medium.
3. Incubate (37 ^◦^C, 200 rpm) until OD_600_ = 0.6 to 0.8
4. Keep around 100 µL of culture before and after induction to run an SDS-PAGE gel and verify the level of overexpression of your protein
5. Add 2 mM IPTG to induce protein expression
6. Incubate further (37 ^◦^C, 200 rpm) for 4 to 5 hours
7. Harvest cells by centrifuging at 6000 g for 20 min at 4 ^◦^C
8. Flash freeze the pellet in liquid N_2_ for storage at −80 ^◦^C until protein purification

#### 3.1.3 Purification

See general Notes 2 and 7.

Cell lysis

1. Thaw the pellet on ice
2. Resuspend in 50 mL of lysis buffer per liter of culture.
3. Lyse the cells by cell disruption (Constant Systems Ltd.), passing the cells at least 3 times through the system and making sure the lysate stays cold.
4. Ultracentrifuge the pellet at 190000 g for 1 h at 4 ^◦^C
5. Keep around 100 µL of both supernatant and resuspended pellet to run and SDS-PAGE and check that your protein is indeed in the supernatant
6. Discard the pellet and filter the supernatant on a 0.22 µm filter.

IMAC crude purification

It is important that this step be done quickly after the lysis, and keeping the supernatant on ice in between, to prevent proteolysis of the protein of interest.

1. Load the supernatant on a 5 mL HisTrap FF crude column (GE Healthcare Life Sciences).
2. Wash the column with several column volumes of buffer A
3. Elute the protein with a mix of buffers A and B. For CtErbB2, the protein elutes around 150 mM imidazole concentration

TEV cleavage and removal

Choose a TEV construct that contains a histidine tag, so that it is easy to separate from the cleaved protein at the same time as the cleaved His-containing tag and the uncleaved construct.

1. Do as many rounds of dilution in buffer A and concentration on an ultrafiltration concentrators as necessary to reach an imidazole concentration below 30 mM and a protein concentration of a few mg/mL.
2. Add TEV protease such that the TEV:protein ratio is around 1:100. This ratio is sufficient for IDPs, which are highly accessible, as shown in the table of the conditions tested (table 3) and the corresponding gel (figure 1) for CtErbB2.
3. Incubate overnight at 4 ^◦^C on a platform rocker
4. Use Ni-NTA resin (around 1 mL resin per liter of culture for CtErbB2) following the manufacturer’s recommendations for gravity-flow purification and buffer A as the equilibration and wash buffer. Tips for efficient purification are given in Note 8.

**Fig. 1.**
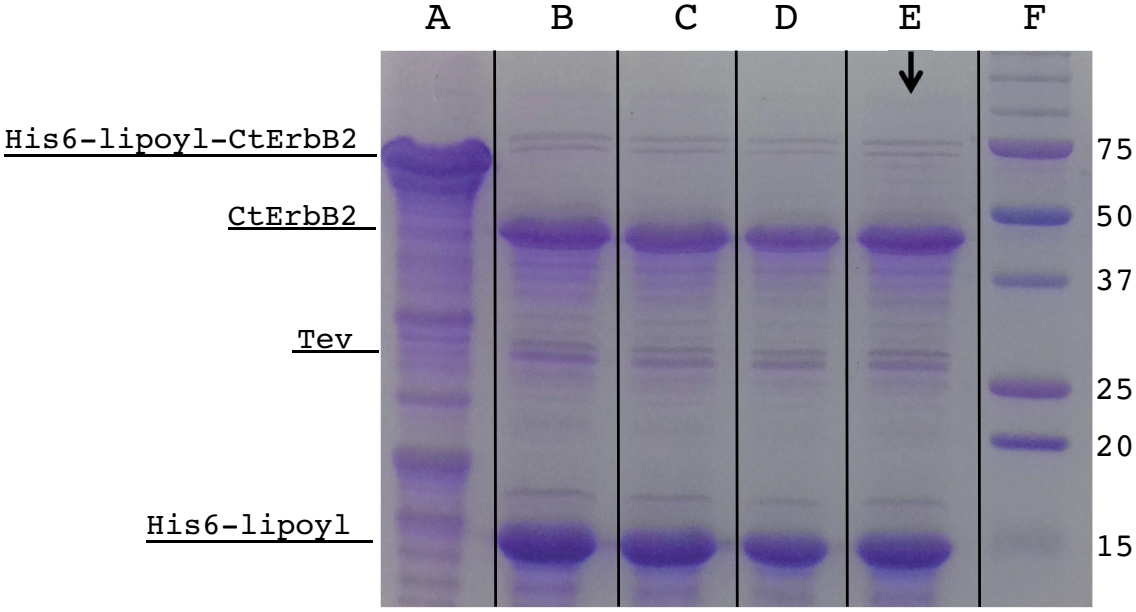
TEV cleavage conditions for CtErbB2 assessed by a 15% SDS-PAGE gel. Lane A is the His6-lipoyl-CtErbB2 before cleavage, and lane F is a protein size marker. Other lanes are numbered as in the table 3. The chosen condition is indicated with an arrow. Notice that IDPs ususally run high than expected (see Note 6).

**Table 3.** TEV cleavage conditions for CtErbB2. Table of the different tests that were run. Chosen conditions are highlighted in gray. Each test corresponds to a lane of the 15% SDS-PAGE gels given for CtErbB2 in **Figure 1**

| **Protein** | **Protein concentration** | **Tev:protein ratio** | **T** | **Duration** | **Gel well** |
|---|---|---|---|---|---|
| CtErbB2 | 2.6 mg/mL | 1:50 | 15 °C | overnight | B |
|  |  | 1:100 |  |  | C |
|  |  | 1:50 | 4 °C |  | D |
|  |  | 1:100 |  |  | E |

SEC final purification

1. Concentrate the protein in the flow-through using an Amicon concentrator down to a volume that is within the recommendation for the SEC column you will use (usually a few hundred *μ*L to a few mL).
2. Perform the final purification step by injecting the sample onto a size exclusion column equilibrated in MES buffer (or your NMR buffer of choice). Notice peculiar elution behaviors of IDPs (see Note 6).
3. Concentrate your protein for a final concentration for 3D NMR of at least 200 µM. For very dynamic IDPs the concentration can be a bit lower than what is usually used for folded proteins, since their dynamics yields intense signals.
4. Optional: The final sample can be boiled for a couple of minutes at 95 ^◦^C, cooled down by leaving it at room temperature and filtered or centrifuged to remove aggregates. This step generally does not affect the IDP, but may help deactivate leftover proteases that affect sample stability needed for long NMR experiments. This step can also be performed before, for example right before of after the IMAC crude purification.

#### 3.1.4 Sample conditions for NMR (buffer, pH)

When discussing intrinsically disordered proteins (IDPs), it is essential to consider that the inherent flexibility of the polypeptide chain has some consequences in key NMR parameters that are often relevant when studying proteins by NMR. It creates new challenges and solutions when compared to the strategies used to study folded proteins. There are two main considerations that are extremely important to consider.

The first consideration is that the NMR relaxation rate constants, in particular the transverse relaxation (*R*_2_), are quite different. Because folded proteins have a more rigid tertiary structure, their overall rotational correlation time (*τ_c_*) is large, leading to efficient transverse relaxation and, consequently, broader NMR peaks. The high *R*_2_ is the major limiting factor in the study of large proteins and complexes. In contrast, IDPs do not exhibit this kind of structural cohesion, displaying high local flexibility across the entire amino acid sequence, which averages out the interactions that drive *R*_2_, resulting in sharp NMR peaks. Thus, the protein size limitation due to peak broadening is not an issue when studying IDPs by NMR. Instead, there is still a size limitation, but it arises from low chemical shift dispersion. This results from a relatively homogeneous chemical environment, with all the nuclei being essentially solvent-exposed. To obtain higher-resolution spectra, specialized hardware such as higher-field magnets and cryoprobes is required as protein length increases, along with pulse sequences that benefit from shorter acquisition times, like SOFAST-HMQC [27] and BEST (Band-selective excitation short-transient) [13], both optimized for minimal perturbation of aliphatic and water ^1^H spins. Shorter acquisition times enable faster experiments, which is particularly important for studying proteins sensitive to proteolysis and for following the kinetics of PTMs *in vitro*.

The second consideration concerns proton exchange with the solvent. The same amino acid solvent exposition that makes the IDPs ideal targets for PTMs due to enzyme accessibility also significantly impacts labile protons, particularly amide protons. Under typical NMR conditions, pH around 7.0 and 25 °C, the H_N_ peaks are often broad or even absent. To reduce this effect, experiment conditions need to be optimized by decreasing the temperature and/or pH. However, this deviation from physiological conditions can strongly affect the enzymatic assays *in vitro*. A practical compromise involves acquiring the 2D ^1^H-^15^N experiments at different temperatures while maintaining pH around 7.0 to achieve a reasonable signal-to-noise ratio, which frequently leads to an acquisition at 5–10 °C [9]. Low pH can also be chosen to slow down the water exchange. When this is not possible or desired, an alternative is to use ^13^C direct detection and perform ^13^C-^15^N experiments, where labile protons are not problematic [29]. For example, the 2D ^13^C-^15^N CON spectra can serve as a protein fingerprint and offer the additional advantage of detecting proline signals, an amino acid commonly found in IDPs but inaccessible by classical 2D ^1^H-^15^N NMR [28].

Given these considerations, the CtErbB2 NMR sample buffer consisted of 40 mM MES (pH 5.6), 200 mM NaCl, and 2 mM TCEP at 298 K. Protein concentrations were 200–400 µM in 200 µL of buffer and 3 mm NMR tubes (see Note 5).

### 3.2 NMR experiments for resonance assignment

#### 3.2.1 Backbone and side-chains assignment

Classical NH-based backbone assignement

The classical protein NH-based NMR experiments remain an important source of information for backbone resonance assignment. As discussed previously, IDPs are more susceptible to proton chemical exchange with the solvent than folded proteins; however, once this effect is mitigated by NMR buffer and temperature optimization, ^1^H-detected experiments are commonly the most sensitive alternative. Here, we chose to perform BEST triple-resonance experiments to decrease the acquisition time and avoid protein degradation issues [13, 15].

The IBS library pulse sequences used to assign the backbone resonances are:

- b_hncagp3d, b_hncocagp3d
- b_hncogp3d, and b_hncacogp3d.
- b_hncacbgp3d, b_hncocacbgp3d

Table 4 shows the NMR key parameters used in these experiments (see Note 9). After data acquisition, each experiment was processed individually using TopSpin, and data analysis was performed using CcpNmr Analysis following the usual backbone assignment routine. In addition, IBS_BT_HNCANH_BB and IBS_BT_HNCOCANH_BB were acquired to facilitate the assignment of crowded regions of the spectra. The acquisition parameters are also available in Table 4. These experiments enable direct sequential connections by linking backbone amides of sequential residues, providing additional information to resolve complex overlapping spin systems and redundancy to confirm assignments when necessary (Figure 2). The HNCANH experiment contains three peaks per spin system, one positive peak for residue *i* and two negative peaks for residues *i* ± 1. The HNCOCANH experiment contains two positive peaks: one for residue *i* + 1 and one for residue *i*.

**Fig. 2.**
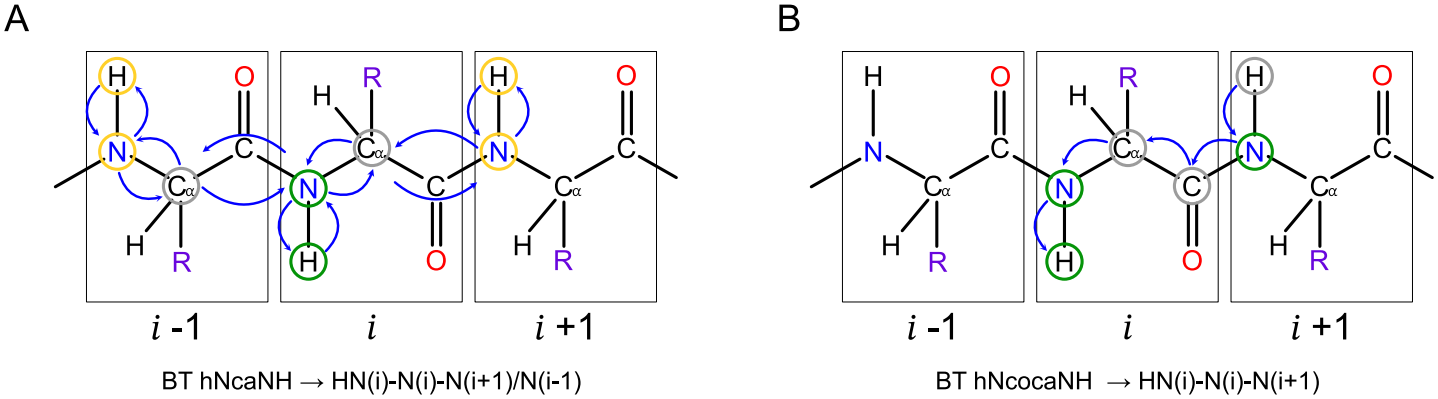
Schematic representation of magnetization transfer in HNCANH and HNCOCANH experiments. The HNCANH experiment (A) provides connections for residue *i* with residues *i* − 1 and *i* + 1, while the HNCOCANH experiment (B) provides connections for residue *i* with residue *i* + 1. The magnetization transfer pathway is represented by blue arrows. The atoms selected along the magnetization transfer processes are circled, in green or yellow circles for those evolving under chemical shift evolution and grey for the others. Yellow and green circled atoms exhibit opposite peaks signs in the spectra. The analysis of these spectra enables direct sequential connections by linking backbone amides of sequential residues.

**Table 4.** Backbone resonances assignment – NMR acquisition parameters used for CtErbB2.

|  | **Exp 1: HNCACB** |  |  | **Exp 2: HN(CO)CACB** |  |  | **Exp 3: HNCA** |  |  | **Exp 4: HN(CO)CA** |  |  | **Exp 5: HNCO** |  |  | **Exp 6: HN(CA)CO** |  |  |
| **Parameter** | **<sup>1</sup>H** | **<sup>15</sup>N** | **<sup>13</sup>C** | **<sup>1</sup>H** | **<sup>15</sup>N** | **<sup>13</sup>C** | **<sup>1</sup>H** | **<sup>15</sup>N** | **<sup>13</sup>C** | **<sup>1</sup>H** | **<sup>15</sup>N** | **<sup>13</sup>C** | **<sup>1</sup>H** | **<sup>15</sup>N** | **<sup>13</sup>C** | **<sup>1</sup>H** | **<sup>15</sup>N** | **<sup>13</sup>C** |
|---|---|---|---|---|---|---|---|---|---|---|---|---|---|---|---|---|---|---|
| TD | 1828 | 64 | 180 | 1828 | 64 | 180 | 1828 | 64 | 64 | 1828 | 64 | 64 | 1828 | 64 | 64 | 1828 | 64 | 64 |
| SW [ppm] | 12 | 26 | 70 | 12 | 26 | 70 | 12 | 26 | 30 | 12 | 26 | 30 | 12 | 26 | 8 | 12 | 26 | 8 |
| O1P [ppm] | 4.7 | 119 | 39 | 4.7 | 119 | 39 | 4.7 | 119 | 54 | 4.7 | 119 | 54 | 4.7 | 119 | 173 | 4.7 | 119 | 173 |
| DS | 32 |  |  | 32 |  |  | 32 |  |  | 32 |  |  | 32 |  |  | 32 |  |  |
| NS | 8 |  |  | 8 |  |  | 8 |  |  | 8 |  |  | 8 |  |  | 8 |  |  |
| D1 [s] | 0.5 |  |  | 0.5 |  |  | 0.5 |  |  | 0.5 |  |  | 0.5 |  |  | 0.5 |  |  |
|  | **Exp 1: HNCANH** |  |  | **Exp 2: HNCOCANH** |  |  |  |  |  |  |  |  |  |  |  |  |  |  |
| **Parameter** | **<sup>1</sup>H** | **<sup>15</sup>N** | **<sup>15</sup>N** | **<sup>1</sup>H** | **<sup>15</sup>N** | **<sup>15</sup>N** |  |  |  |  |  |  |  |  |  |  |  |  |
| TD | 2742 | 128 | 128 | 2742 | 128 | 128 |  |  |  |  |  |  |  |  |  |  |  |  |
| SW [ppm] | 12 | 26 | 26 | 12 | 26 | 26 |  |  |  |  |  |  |  |  |  |  |  |  |
| O1P [ppm] | 4.7 | 119 | 119 | 4.7 | 119 | 119 |  |  |  |  |  |  |  |  |  |  |  |  |
| DS | 32 |  |  | 32 |  |  |  |  |  |  |  |  |  |  |  |  |  |  |
| NS | 2 |  |  | 4 |  |  |  |  |  |  |  |  |  |  |  |  |  |  |
| D1 [s] | 0.15 |  |  | 0.15 |  |  |  |  |  |  |  |  |  |  |  |  |  |  |

HADAMAC experiments to confirm assignments and separate overlapped peaks

To support and confirm the protein backbone resonance assignment, HADAMAC (HADamard-encoded AMino-ACid-type-editing) experiments were performed [14]. These amino acid-type edited experiments enable discrimination of seven groups of residues based on side-chain ^13^C-^13^C and ^13^C-^1^H multiplicity, presence and chemical shift range of ^13^C_β_, and the number of carbonyl and aliphatic ^13^C_γ_, facilitating resolution of ambiguous assignments. The pulse sequence (IBS_seqHADAMAC) is also available in the NMRlib 2.0 package, making data acquisition straightforward. The main point to consider when setting up the experiment is that in the indirect dimension, the total number of points (TD) must equal the number of planes multiplied by the real number of points in TD per plane. For example, in table 5, the total number of points along F_1_ is 2128, which corresponds to 266 points for each of the 8 output planes.

**Table 5.** HADAMAC – NMR Acquisition Parameters used for CtErbB2.

| **Parameter** | **<sup>1</sup>H** | **<sup>15</sup>N** |
|---|---|---|
| TD | 1816 | 2128 |
| SW [ppm] | 12 | 23 |
| O1P [ppm] | 4.7 | 118.5 |
| DS | 32 |  |
| NS | 4 |  |
| D1 [s] | 1.2 |  |

The output 2D spectrum should be processed into individual planes for proper spectral analysis using the au program ‘split_hadamac’ in the TopSpin command line. Each resulting plane contains amide cross-peaks labeled according to the preceding residue (*i* − 1) in the sequence. The planes display: (1) Asn-Asp, (2) Thr, (3) Val-Ile-Ala, (4) Aromatic (Phe, His, Trp, Tyr) and Cys as positive peaks, and the Arg, Glu, Lys, Pro, Gln, Met, Leu as negative peaks, (5) Gly, (6) Ser, (7) any residue, and (8) any residue except proline (Figure 3). Analysis of the results can be performed using CcpNmr Analysis by comparing these planes with the 2D ^15^N-^1^H spectrum of the assigned protein or with a 3D reference spectrum that contains information about the residue *i* − 1.

**Fig. 3.**
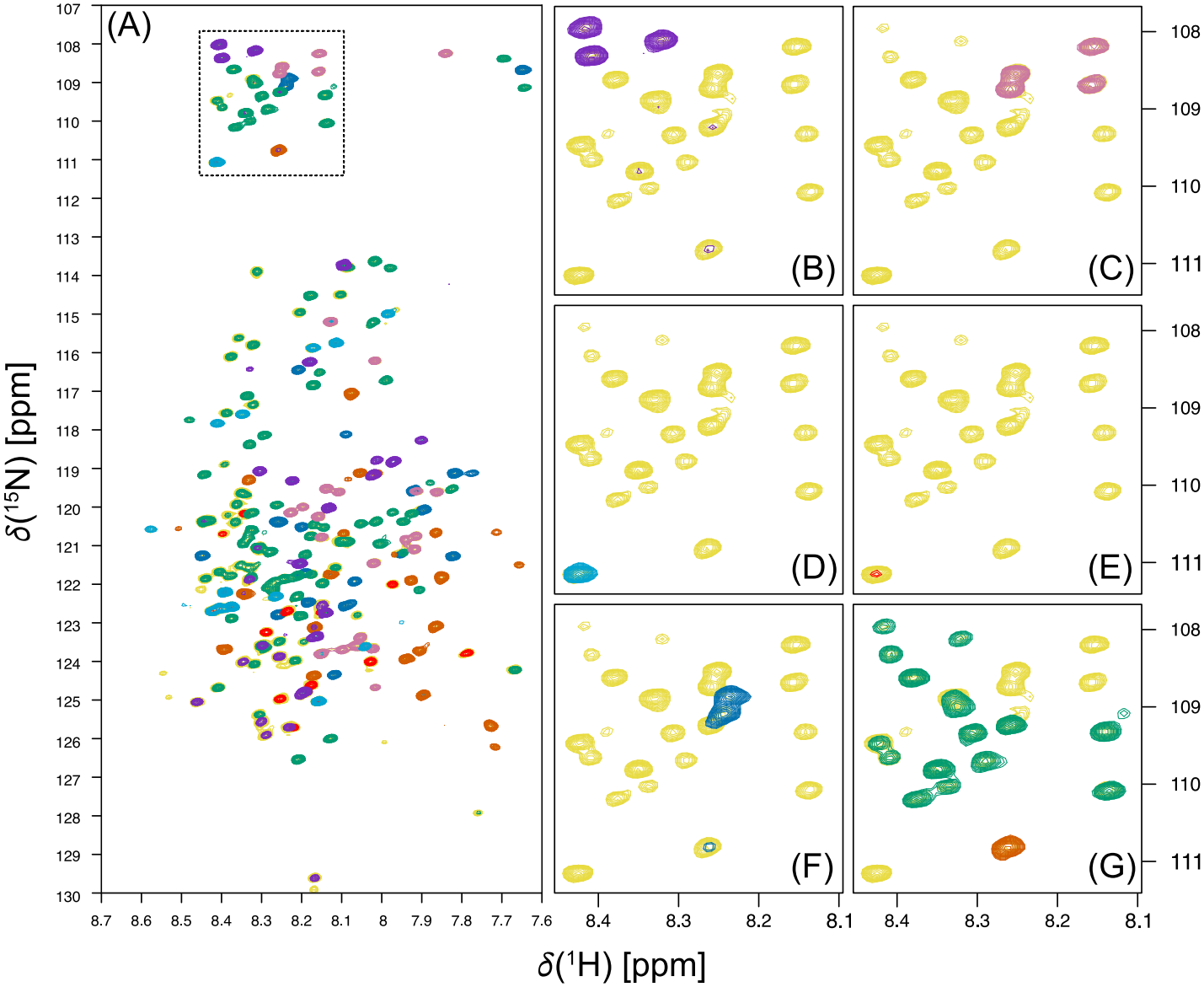
HADAMAC CtErbB2 spectra. (A) Superimposition of all planes highlighting the glycine region. The reference spectrum (yellow) is fully superposable to a 2D ^1^H-^15^N spectrum. The other planes are: (B) Val-Ala-Ile (violet); (C) Gly (pink); (D) Ser (cyan); (E) Thr (red); (F) Asn-Asp (blue); (G) Aromatics (Phe, His, Trp, Tyr)-Cys (positive peaks/orange); Rest (Arg, Glu, Lys, Pro, Gln, Met, Leu) (negative peaks/green).

The HADAMAC spectra for CtErbB2 are shown in Figure 3. This approach is especially useful in highly crowded spectral regions, such as the glycine region. However, it is essential to analyze all planes together (see Note 10).

Carbon-detected experiments for signal dispersion and proline assignments

Even when employing the aforementioned strategies, the low proton dispersion remains a challenge for correct assignment of protein resonances in crowded regions. In such cases, one solution is to utilize alternative approaches that sidestep this limitation. Here, we acquired a 2D CON spectrum, which is simple to interpret and presents two major advantages. First, the higher chemical shift dispersion of ^13^C relative to ^1^H in standard 2D ^15^N-^1^H spectra is especially useful for assigning crowded regions, such as the glycine region. Second, this experiment exclusively involves non-exchangeable nuclei, thus avoiding missing peaks due to solvent exchange. Moreover, proline signals are present in this 2D spectrum, providing a protein fingerprint that contains information about the full-length protein sequence [7, 28].

The pulse sequence chosen to run this experiment was c_con_iasq, available in the Bruker library. Data were acquired using the parameters listed in Table 6 and processed with the command ‘splitcomb ipap 2’. The resulting spectrum displays correlations between carbonyl carbon atoms (CO) of the preceding amino acid residue (*i* − 1) and the nitrogen atoms (N) of residue *i*. Figure 4 shows the proline signals of the protein, which are well isolated from the other protein signals in the nitrogen dimension. The assigned proline peaks are surrounded by low-intensity peaks, which may correspond to a low population of prolines in the cis conformation or simply noise, as direct detection makes this experiment less sensitive.

**Fig. 4.**
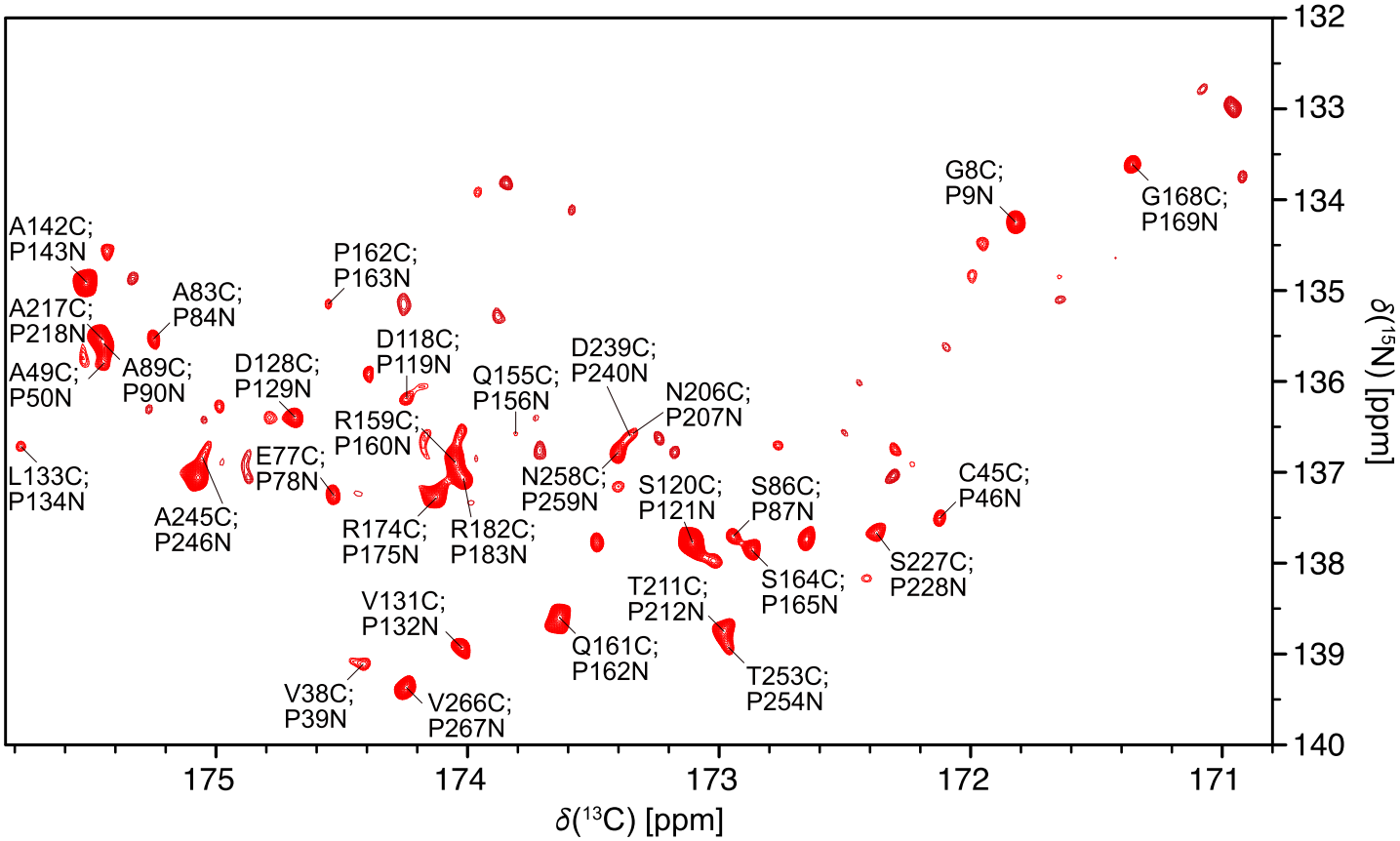
Proline region in a 2D CON spectrum of CtErbB2. This experiment facilitates proline identification, serving as a fingerprint spectrum of this amino acid. As indicated by the assignment, the cross-peaks are composed of the CO resonance of the preceding residue (*i* − 1) and the N resonance of the following residue (*i*). The proline cross-peaks are well isolated from the rest of the protein, with nitrogen chemical shifts around 133–140 ppm.

**Table 6.**
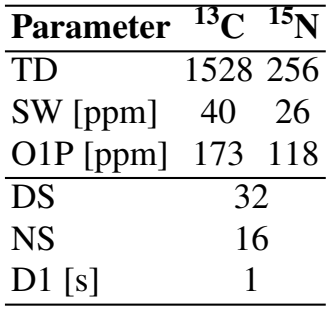
2D CON – NMR Acquisition Parameters used for CtErbB2.

| **Parameter** | **<sup>13</sup>C** | **<sup>15</sup>N** |
|---|---|---|
| TD | 1528 | 256 |
| SW [ppm] | 40 | 26 |
| O1P [ppm] | 173 | 118 |
| DS | 32 |  |
| NS | 16 |  |
| D1 [s] | 1 |  |

H_α_-based experiments for proline assignment

The presence of prolines in structured proteins is limited due to their capacity to disrupt regular secondary structure elements. The disordered nature of IDPs not only permits a higher proline content than in their structured counterparts but can also play a critical role in biological function. Thus, proline assignment is essential to obtain complete information about an IDP [28].

CtErbB2 contains 44 prolines distributed throughout the sequence. H_α_-based experiments are here very useful to identify these residues and assign the resonances. Similar to the 2D CON experiment, these experiments avoid using labile protons for magnetization transfer or detection. Since backbone aliphatic protons (^1^H_α_) are used as the starting polarization source, there is a significant increase in experimental sensitivity compared to carbon-detected experiments. We collected HCAN, HCANi, and HACA(CO)N 3D spectra, all correlating ^1^H_α_ and ^13^C_α_ of residue i to ^15^N of residue *i* and/or *i* + 1. The pulse sequences are available in the Bruker library under the names hcangp3d, hacanigp3d, and hcacongp3d. The acquisition parameters are listed in Table 7. Data were processed using TopSpin and analyzed using CcpNmr Analysis.

**Table 7.** ^1^H_α_-based experiments – NMR Acquisition Parameters used for CtErbB2.

|  | **Exp 1: 3D HCAN** |  |  | **Exp 2: 3D HCANi** |  |  | **Exp 3: 3D HACA(CO)N** |  |  |
| **Parameter** | **<sup>1</sup>H** | **<sup>13</sup>C** | **<sup>15</sup>N** | **<sup>1</sup>H** | **<sup>13</sup>C** | **<sup>15</sup>N** | **<sup>1</sup>H** | **<sup>13</sup>C** | **<sup>15</sup>N** |
|---|---|---|---|---|---|---|---|---|---|
| TD | 1828 | 60 | 90 | 1828 | 80 | 90 | 1922 | 80 | 120 |
| SW [ppm] | 12 | 32 | 26 | 12 | 32 | 26 | 12 | 22 | 26 |
| O1P [ppm] | 4.7 | 54 | 119 | 4.7 | 54 | 119 | 4.7 | 51 | 118 |
| DS | 32 |  |  | 32 |  |  | 16 |  |  |
| NS | 8 |  |  | 8 |  |  | 4 |  |  |
| D1 [s] | 1 |  |  | 1 |  |  | 1 |  |  |

Side-chain assignment and proline cis-trans isomerization

Proline residues can spontaneously adopt either cis or trans conformations (figure 5A) without catalysis by peptidyl-prolyl cis/trans isomerase enzymes. The trans isomer is the predominant conformation, typically comprising 70 % – 97 % of the population at each site in such unfolded chains at room temperature [18]. This means that for each proline residue, a small population of the cis conformation exists and at high sample concentration and sufficient scans, the 2D ^1^H-^15^N spectrum and the 3D spectra used to protein assignment of an IDP exhibit a series of low-intensity peaks arising from this conformational heterogeneity (figure 5B). This peak doubling affects residues neighboring prolines, up to 3–4 positions away (*i* ± 3 to *i* ± 4) in the sequence, requiring careful analysis [1].

**Fig. 5.**
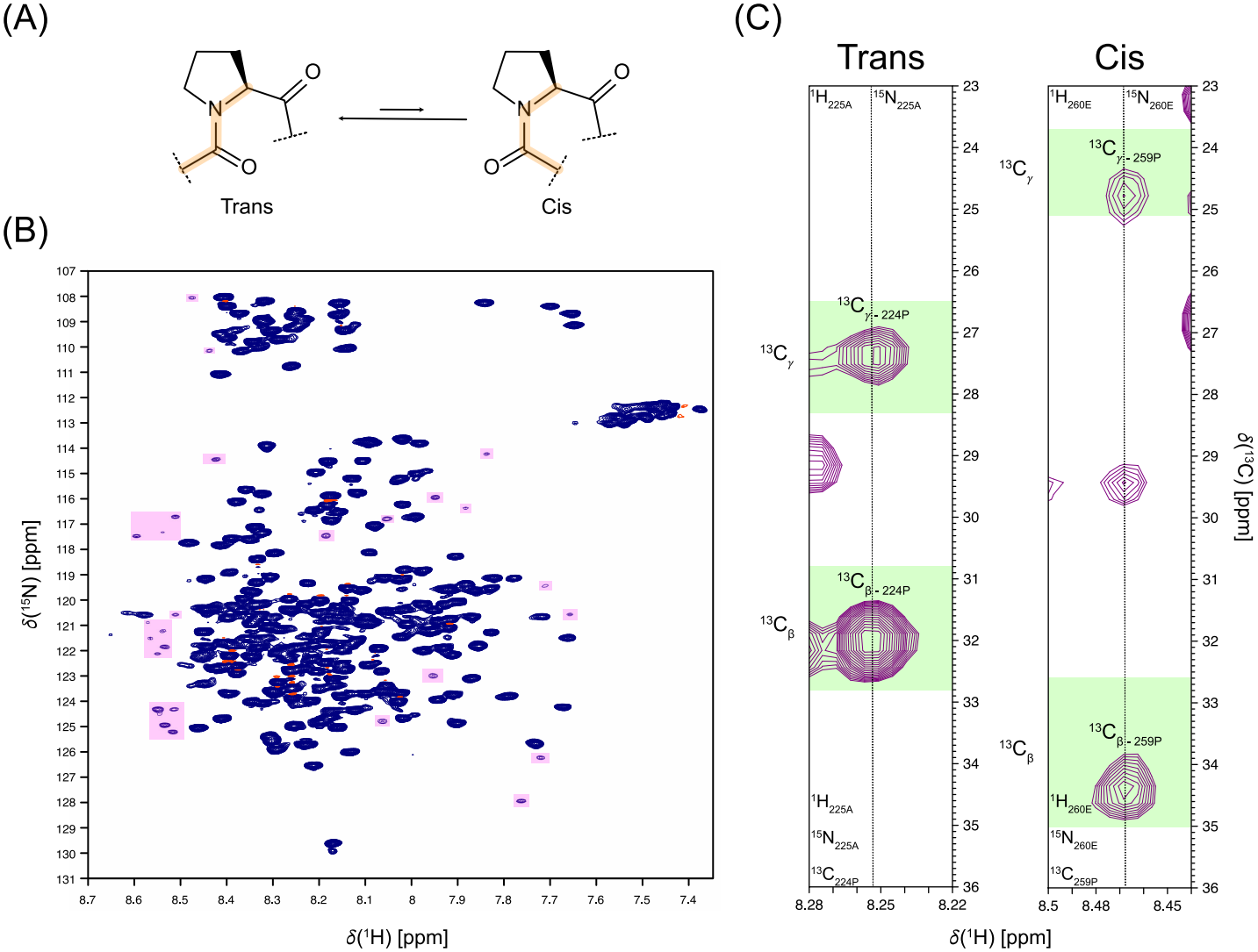
Cis/trans isomerization of the proline peptide bond. (A) Proline cis and trans conformers. (B) CtErbB2 2D ^1^H-^15^N spectrum showing several low-intensity peaks, likely arising from residues neighboring cis-prolines (highlighted in pink boxes). (C) (H)CC(CO)NH spectrum used to assign proline residues and identify their conformation. The trans conformation is expected to exhibit [^13^C_β_, ^13^C_γ_] chemical shift pairs in the range of [31.8 ± 1.0; 27.4 ± 0.9] ppm, while those of cis-proline residues should be around [33.8 ± 1.2. 24.4 ± 0.7] ppm, as shown in the green boxes.

Regarding the biological role, some studies have shown that regulatory mechanisms and local structure can depend on proline conformation, highlighting the importance of identifying prolines in the cis conformation. This can be especially important for proline-rich proteins such as some IDPs. To assign amino acid side chains, including prolines, and identify their conformation, we performed 3D HBHANH, HBHA(CO)NH, H(C)C(CO)NH, and (H)CC(CO)NH experiments.

All these experiments are available in the Bruker library under the names hbhanhgpwg3d, hbhaconhgpwg3, hccconhgp3d3, and hccconhgp3d2. The acquisition parameters are listed in Table 8. The side-chain assignment followed the usual method, similar to that used for folded proteins. To identify proline conformations, ^13^C_β_ and ^13^C_γ_ chemical shifts and their intensities in the (H)CC(CO)NH spectrum were analyzed. Indeed, X-Pro peptide bonds (where X is any amino acid) in the trans conformation are expected to exhibit [^13^C_β_; ^13^C_γ_] chemical shift pairs in the range of [31.8 ± 1.0; 27.4 ± 0.9] ppm, while those of cis proline residues should be around [33.8 ± 1.2; 24.4 ± 0.7] ppm (figure 5C) [31]. Thus, the identification process requires identifying both resonances and determining which are more intense to establish the predominant conformation.

**Table 8.** Side-chain assignment and proline cis-trans isomerization – NMR Acquisition Parameters used for CtErbB2.

|  | **Exp 1: 3D HBHANH** |  |  | **Exp 2: 3D HBHA(CO)NH** |  |  | **Exp 3: 3D H(C)C(CO)NH** |  |  | **Exp 4: 3D (H)CC(CO)NH** |  |  |
| **Parameter** | **<sup>1</sup>H** | **<sup>15</sup>N** | **<sup>1</sup>H** | **<sup>1</sup>H** | **<sup>15</sup>N** | **<sup>1</sup>H** | **<sup>1</sup>H** | **<sup>15</sup>N** | **<sup>13</sup>C** | **<sup>1</sup>H** | **<sup>15</sup>N** | **<sup>1</sup>H** |
|---|---|---|---|---|---|---|---|---|---|---|---|---|
| TD | 1816 | 48 | 350 | 1816 | 48 | 512 | 1828 | 90 | 180 | 1828 | 90 | 180 |
| SW [ppm] | 12 | 25 | 12 | 12 | 25 | 12 | 12 | 26 | 70 | 12 | 26 | 6.0 |
| O1P [ppm] | 4.7 | 118 | 4.7 | 4.7 | 117 | 4.7 | 4.7 | 119 | 39 | 4.7 | 119 | 4.7 |
| DS | 32 |  |  | 32 |  |  | 32 |  |  | 32 |  |  |
| NS | 8 |  |  | 8 |  |  | 2 |  |  | 2 |  |  |
| D1 [s] | 1 |  |  | 1 |  |  | 1 |  |  | 1 |  |  |

**Table 9.** DNN approach for decoupling aromatic residues – NMR Acquisition Parameters used for CtErbB2.

| **Parameter** | **<sup>1</sup>H** | **QF** | **<sup>13</sup>C** |
|---|---|---|---|
| TD | 1538 | – | 400 |
| SW [ppm] | 10 | – | 30 |
| O1P [ppm] | 4.7 | – | 125 |
| DS | 64 |  |  |
| NS | 8 |  |  |
| D1 [s] | 1 |  |  |

**Table 10.**
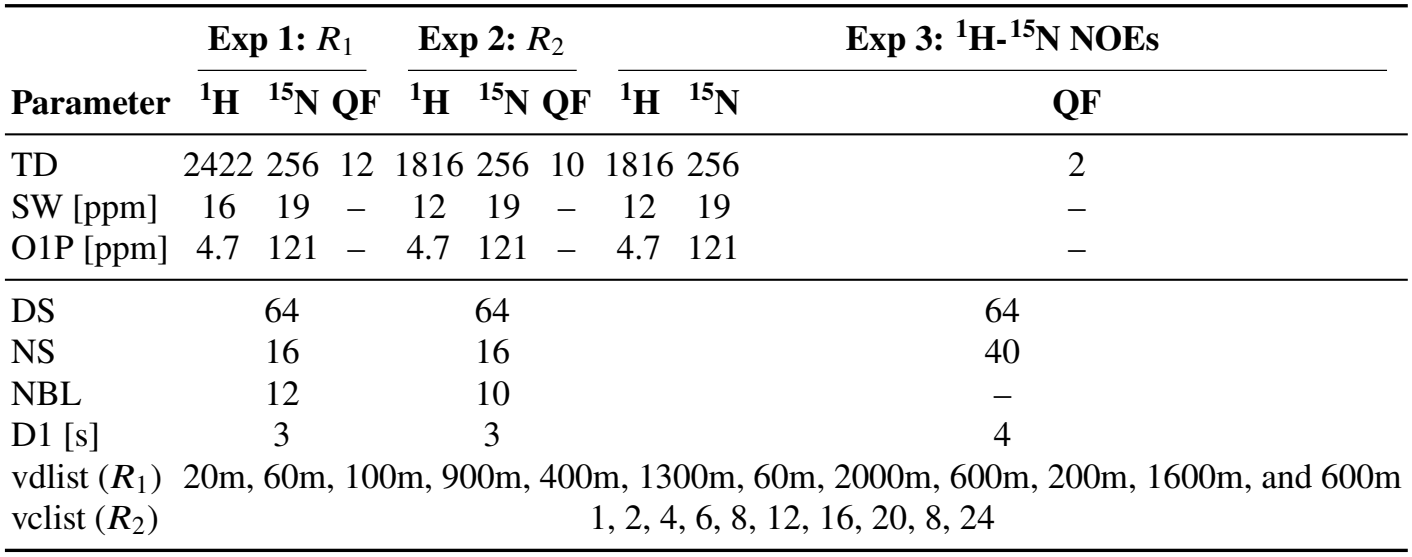
^15^N Relaxation experiments – NMR Acquisition Parameters used for CtErbB2.

|  | **Exp 1:** *R*<sub>1</sub> |  |  | **Exp 2:** *R*<sub>2</sub> |  |  | **Exp 3: <sup>1</sup>H-<sup>15</sup>N NOEs** |  |  |
| **Parameter** | **<sup>1</sup>H** | **<sup>15</sup>N** | **QF** | **<sup>1</sup>H** | **<sup>15</sup>N** | **QF** | **<sup>1</sup>H** | **<sup>15</sup>N** | **QF** |
|---|---|---|---|---|---|---|---|---|---|
| TD | 2422 | 256 | 12 | 1816 | 256 | 10 | 1816 | 256 | 2 |
| SW [ppm] | 16 | 19 | – | 12 | 19 | – | 12 | 19 | – |
| O1P [ppm] | 4.7 | 121 | – | 4.7 | 121 | – | 4.7 | 121 | – |
| DS | 64 |  |  | 64 |  |  | 64 |  |  |
| NS | 16 |  |  | 16 |  |  | 40 |  |  |
| NBL | 12 |  |  | 10 |  |  | – |  |  |
| D1 [s] | 3 |  |  | 3 |  |  | 4 |  |  |
| vdlist (***R***<sub>1</sub>) | 20m, 60m, 100m, 900m, 400m, 1300m, 60m, 2000m, 600m, 200m, 1600m, and 600m |  |  |  |  |  |  |  |  |
| vclist (***R***<sub>2</sub>) | 1, 2, 4, 6, 8, 12, 16, 20, 8, 24 |  |  |  |  |  |  |  |  |

#### 3.2.2 Tyrosine phosphorylation

Phosphorylation is one of the most common PTMs. It is introduced into the polypeptide chain by kinases through the addition of a phosphoryl group, which can modify serine, threonine, or tyrosine residues. This modification can impact the local structure and regulate the protein compactness level based on amino acid composition. The introduction of a charge negative plays a crucial role in protein interaction with partners, with several signaling cascades and cell cycle regulation mechanisms relying on the phosphorylation of at least one of their members [19, 10].

Tyrosine phosphorylation identification is not as evident as for serine and threonine. The position of the phosphoryl group at the distal end of the side-chain aromatic ring results in a less pronounced chemical shift perturbation on the HN resonances, which remain in the same region as the other backbone amide signals. In proteins with one or few phosphorylation sites, 1D ^31^P NMR spectra might be sufficient to answer some specific questions [2]. However, for complex cases, alternative solutions are required, such as using 2D ^1^H-^13^C correlation experiments to probe phosphorylation. The CH*_ε_* resonances experience a downshift of about 3 ppm upon tyrosine phosphorylation. Although usually the most viable alternative, the analysis of the 2D ^1^H-^13^C spectra of the aromatic region can be challenging for IDPs containing several aromatic residues due to peak splitting from ^1^ *J_CC_* couplings and the limited chemical shift dispersion of solvent-exposed phospho-tyrosines.

To obtain a high-resolution ^1^H-^13^C correlation map with sharper single peaks in the ^13^C dimension and quantitative peak intensities, Shukla et al. [33] developed a solution using a deep neural network (DNN) for homonuclear carbon decoupling within aromatic side chains (Figure 6). The pulse sequence was designed as a two-plane pseudo-3D HMQC experiment incorporating a core element (Figure 6A). The first plane is a standard HMQC experiment, whereas the second plane incorporates a core element that allows the ^1^ *J*_CC_ coupling to evolve for 2.4 ms. The software FID-NET-2 (available on GitHub: https://github.com/gogulan-k/FID-Net) can identify the multiplets and reconstruct a decoupled spectrum (Figure 6B). This approach provides the spectral resolution necessary to resolve crowded regions containing not only CH*_ε_* resonances (Figure 6C), which are the most affected by phosphorylation, but also the less impacted CH*_δ_* resonances (Figure 6D). Furthermore, the reconstruction is quantitative, enabling its use for monitoring phosphorylation kinetics.

**Fig. 6.**
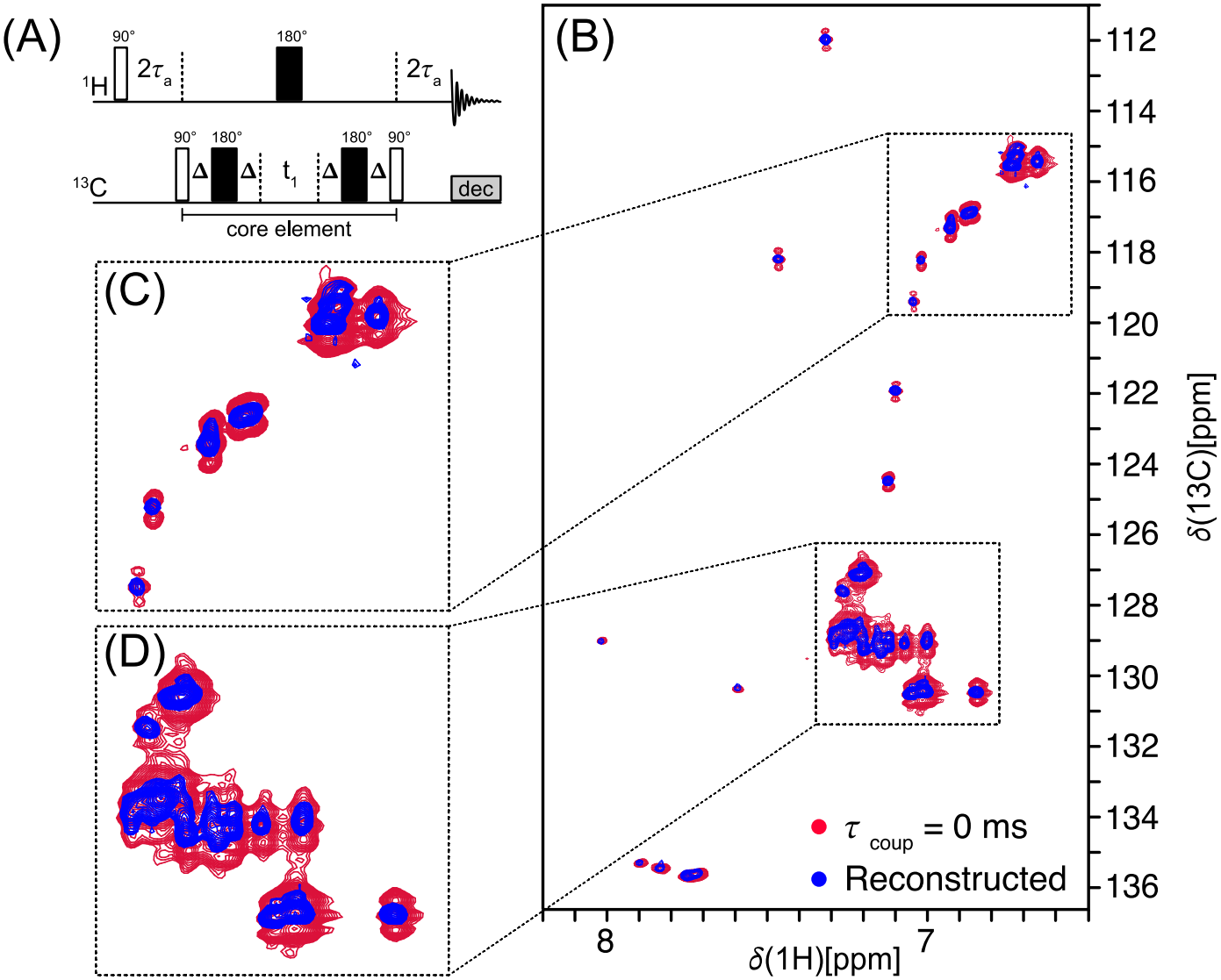
Deep neural network (DNN) approach for inspecting tyrosine phosphorylation. (A) Pulse sequence core element containing a 4Δ delay necessary for ^13^C-^13^C scalar coupling evolution. The pulse sequence generates a pseudo-3D spectrum of the aromatic side-chain region containing coupled ^1^H-^13^C cross-peaks for tyrosine, phenylalanine, tryptophan, and histidine. These multiplets are identified by the DNN and converted into singlets. (B) Superimposition of the 2D ^1^H-^13^C spectra showing the coupled reference spectrum (red) and the FID-NET-2 reconstructed spectrum (blue). An enhanced spectral resolution is observed in the regions containing (C) CH*_ε_* signals (∼ 6.7/117.7 ppm, ^1^H-^13^C) and (D) CH*_δ_* signals (∼ 6.9/132.4 ppm, ^1^H-^13^C), facilitating their identification in these crowded regions.

### 3.3 NMR experiments for the characterization of conformation and dynamics

#### 3.3.1 Secondary structure propensities

SSP scores

When studying structured proteins by NMR, the secondary structure content is often predicted using ^1^H, ^13^C, and ^15^N chemical shift values from backbone assignment as input in TALOS+. However, due to its conceptualization, TALOS+ is not suitable for detecting subtle chemical shift variations caused by the transient structures that IDPs can adopt.

To identify secondary structure propensities more precisely, we used SSP. This software (https://pound.med.utoronto.ca/software.html) calculates the secondary chemical shift using Δ*δ* = *δ_observed_* − *δ_coil_*, representing the difference between the experimentally observed chemical shift and the expected random-coil value. It then compares these Δ*δ* values with reference values for *α*-helical and *β*-strand conformations, combines and weights information from several nuclei, and averages neighboring residues to reduce noise [17] (see Note 11).

The SSP scores distinguish between compact structures (often *α* helices) that have positive scores and extended structures that have negative scores. While these extended structures are often interpreted as *β* sheets in folded proteins, these are rare in IDPs. The negative scores more often correspond to polyproline II (PPII) helices, especially in proline-rich proteins such as CtErbB2. To distinguish PPII helices from *β* sheets, other experiments are needed.

Scalar couplings

In proteins, proton scalar couplings, noted J_HH_ couplings, depend on dihedral angles. It thus gives information about secondary structures. According to [11], the dihedral angle *φ* is given by: ^3^ *J_HH_* (*φ*) = *Ccos*(2*φ*) + *Bcos*(*φ*) + *A*, where the Karplus parameters A, B and C depend on the sequence of the protein and experimental conditions. In IDPs, scalar couplings are particularly interesting because unlike SSP scores, they differe between *β* sheets and PPII helices. They are therefore complementary.

1. Measure ^3^J_HNH_*_α_* couplings using the Bruker-implemented version of the 3D HNHA experiment of Vuister and Bax [38, 39], called hnhagp3d. This experiment has three dimensions: a nitrogen and two proton dimensions. It gives diagonal peaks at (*F*_1_, *F*_2_, *F*_3_) = (*ω_N_*, *ω_HN_*, *ω_HN_*) and cross-peaks at (*F*_1_, *F*_2_, *F*_3_) = (*ω_N_*, *ω_H α_*, *ω_HN_*), as shown in figure 7.
2. Calculate the ^3^J_HNH_*_α_* values using, for each residue, the equation

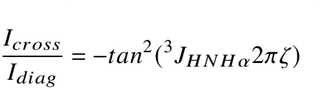

where *I_cross_* and *I_diag_* are the intensities of the cross and diagonal peaks, respectively, for that residue and 2*ζ* is the total time during which there is evolution of the ^3^J_HNH_*_α_* coupling.
3. To interpret the obtained values, the experimental couplings can be compared to values calculated for one’s specific protein sequence using the server https://spin.niddk.nih.gov/bax/nmrserver/rc_3Jhnha/ [32]. ^3^J_HNH_*_α_* values above the random coil ones indicate propensity for *β*-sheets, while *α* helices yield lower values. PPII helices display values that are close or slightly lower than random coil [34].

**Fig. 7.**
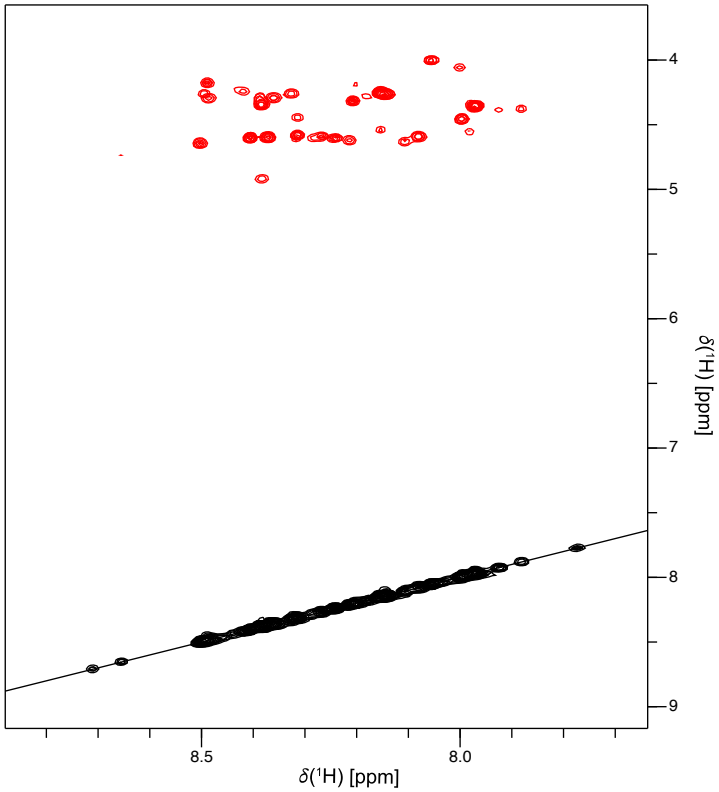
Representative nitrogen plane of an HNHA 3D spectrum of CtErbB2 for scalar couplings measurement. Positive (diagonal) peaks are in black and negative (cross-) peaks are in red.

#### 3.3.2 Local dynamics via ^15^N relaxation experiments ***R***_1_, ***R***_2_, NOEs

Longitudinal (*R*_1_) and transverse (*R*_2_) ^15^N relaxation rates, together with steady-state heteronuclear *{*^1^H*}*–^15^N nuclear Overhauser effect values (hereafter referred to as *{*^1^H*}*–^15^N NOEs), are the routine NMR parameters that are recorded to investigate protein dynamics. The three parameters are sensitive to different timescales for the reorientation of the N–H bond: *{*^1^H*}*–^15^N NOEs probe frequencies in the range of the proton resonance, reporting on dynamics on the sub-ns timescale, while *R*_1_ and *R*_2_ rates are mainly sensitive to contributions in the range of the nitrogen frequency, that is a few ns. In addition, *R*_2_ rates are sensitive to slower, *μ*s to ms timescale dynamics which correspond to exchange processes commonly observed in proteins.

For a denatured (or disordered) protein, a simple polymer model described by [30] shows relaxation parameters that exhibit bell-shaped profiles. The profile is flat at the center of the protein, but there is increased flexibility (decreased *R*_1_, *R*_2_, and *{*^1^H*}*–^15^N NOEs) at the chain termini. This increase is governed by the length of the polymer’s statistical element, which is empirically about 7 residues for a denatured protein. Deviation from this bell-shaped profile suggests deviation from a typical random coil behavior. However, the detailed interpretation of NMR relaxation data to describe the behavior of intrinsically disordered proteins is not trivial is still under development, as reviewed by [26] and [16]. ^15^N relaxation can contribute to IDP studies by providing site-specific, quantitative information about fast local motions, backbone dihedral-angle dynamics, longer-range motions, segmental dynamics, and correlated motions between residues.

^15^N relaxation data are typically acquired at at least two magnetic fields (950 MHz and 600 MHz in our case) to exploit their different field dependence, allowing better characterization of molecular motions and relaxation mechanisms. The NMR experiments are available in the Bruker TopSpin library under the names hsqct1etf3gpsi3d.2, hsqct2etf3gpsi3d, and trnoef3gpsi3d. Table 10 shows the main NMR parameters employed to study CtErbB2. These experiments are quite sensitive to temperature variations, so the number of dummy scans should be increased to allow the system to stabilize. Due to low sensitivity, the number of scans should be higher than that used for other experiments.

These experiments are pseudo-3D experiments; thus, after data acquisition and processing using TopSpin or NMRPipe, the planes must be extracted, one for each element in the vdlist (*R*_1_) or vclist (*R*_2_). In addition, at least one of these points should be measured three times for error calculation. The *{*^1^H*}*–^15^N NOEs consist of two planes. For data analysis using the relaxation module of CcpNmr Analysis v3, we converted the vclist into a delay list by multiplying each point by the delay d31. Relaxation rates were extracted by fitting the curves to a mono-exponential decay, and *{*^1^H*}*–^15^N NOEs were calculated as the intensity ratio of each peak in the experiments with and without proton saturation.

#### 3.3.3 RDC measurements

Different media can be used to introduce alignment and measure protein residual dipolar couplings (RDCs). Common ones include bacteriophages, bicelles and liquid crystals, which yield strong RDCs (up to dozens of Hz). In the case of CtErbB2 PEG-hexanol liquid crystals interacted strongly with the protein, broadening the peaks. We therefore tried another, more rarely used, alignment medium: stretched polyacrylamide gels, described in [4]. It showed no interaction with CtErbB2, and had the advantage of being non-destructive to the sample which can be recovered using a simple dialysis.

Preparation of dry acrylamide gels (several days to months in advance)

1. Polymerize 6% acrylamide gel in your protein NMR buffer in a 6 mm cylindrical chamber
2. Cut the gel into 1 cm-long cylinders
3. Dialyze in water overnight
4. Dry the cylinders at room temperature for several days (see Note 12).

RDC measurement

1. Record a BEST-type ^1^H-^15^N HSQC-IPAP spectrum of the protein in the standard NMR buffer to measure N-H scalar couplings.
2. In the 6 mm chamber, rehydrate one of the dried gel cylinder with 300 *μ*L of the very same protein solution. Let the rehydration happen for two days (until the measured couplings are stable).
3. Carefully transfer the rehydrated gel to an open-ended 5 mm Shigemi tube. It forces the gel to stretch, making this step very delicate as a cracked gel can make it unusable.
4. Let the gel stretch and equilibrate overnight before closing it.
5. Check the obtained alignment by measuring a 1D deuterium spectrum (figure 8, left) to measure its quadripolar splitting. This allows to measure the strength of the alignment and normalize different experiments (for example to have duplicates and estimate experimental errors).
6. Record the exact same BEST-type ^1^H-^15^N HSQC-IPAP as step 1. This spectrum will allow the measurement of the sum of the scalar coupling and RDC for each peak. An example of such spectrum is shown in figure 8 (Right).

**Fig. 8.**
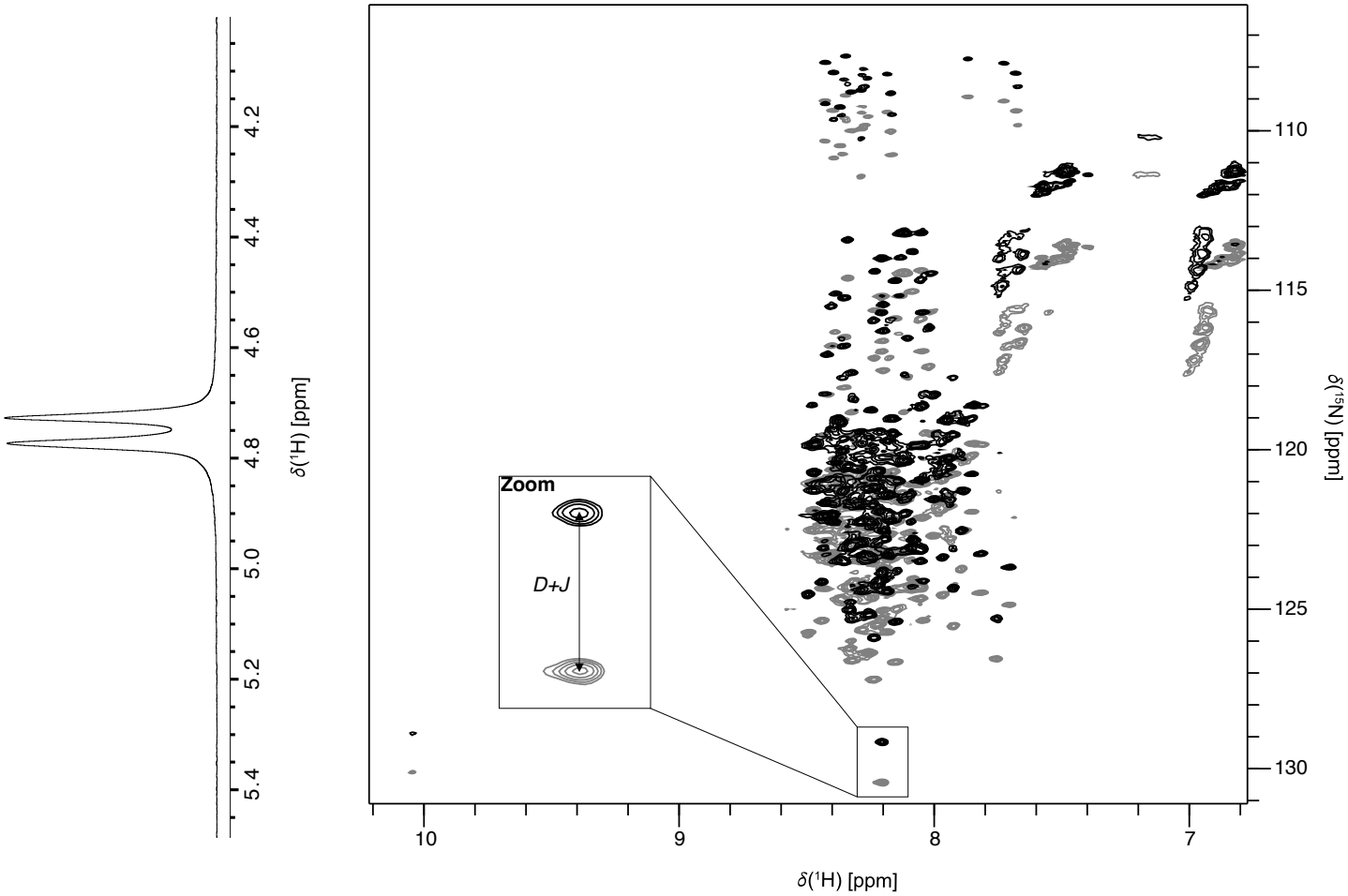
Spectra for RDC measurement in CtErbB2. (Left) 1D ^2^H spectrum to measure the quadripolar splitting (indicating the level of alignment of the medium) and normalize the results if necessary (if RDCs are measured in replicates). (Right) Difference (black) and sum (grey) of the in-phase and antiphase HSQC-IPAP spectra in the stretched gel medium.

#### 3.3.4 Paramagnetic Relaxation Enhancement to assess long-range contacts

Two of the most common paramagnetic probes used for PRE experiments are 3-(2-Iodoacetamido)-PROXYL (IAP) and S-(1-oxyl-2,2,5,5-tetramethyl-2,5-dihydro-1H-pyrrol-3-yl)methyl methanesulfonothioate (MTSL). However, IAP is commonly sold as a racemic mixture, which yields peak doubling in the coupled protein and complicates intensity analysis. Therefore, MTSL is preferred.

1. Create protein mutants that contain single cysteines, preferably by mutating serines into cysteines and/or removing unwanted cysteines by mutating them to serines.
2. Make sure that the protein sample is reduced with 10 mM TCEP
3. Remove TCEP using ZebaSpin Desalting columns (ThermoScientific)
4. Incubate with MTSL (1:10 protein:MTSL molar ratio) at 15°C overnight in a 20 mM sodium borate buffer at pH 8.0
5. Exchange buffer to the NMR buffer, removing the excess MTSL, by dialysis or concentration-dilution cycles.
6. Take a small portion of the sample to check the MTSL coupling by MALDI-TOF mass spectrometry. The coupling is usually close to 100%
7. Record an HSQC spectrum of this paramagnetic form. The intensities in this spectrum are noted *I*
8. Reduce the sample with ascorbic acid (1:6 protein:ascorbic acid molar ratio)
9. Record another HSQC spectrum on this reduced sample, with the same parameters as the first HSQC. This spectrum will be the reference spectrum in the intensity ratio calculation (*I*_0_ in *I*/*I*_0_).
10. Check that the spectra of the uncoupled protein and coupled reduced protein show only localized chemical shift perturbations next to the coupling sites, indicating no conformational influence of the paramagnetic probe.
11. If this condition is met, calculate and plot *I*/*I*_0_ for each amino acid.

In the case of CtErbB2, we used four mutants of CtErbB2 to probe potential long range contacts along the protein, from four different experiments:C1133S,C1032S, (C1032S, C1133S, S1214C), and (C1032S, C1133S, S1235C) (for respective paramagnetic tag positions of C1032, C1133, C1214, and C1235). The results allowed us to identify several long range contacts along CtErbB2 [24] (see Note 13).

### 3.4 Interpreting NMR data and generating conformational ensembles

Once NMR data is recorded and analysed, an overall picture of the conformational ensemble starts to emerge. In the case of CtErbB2, the results of the NMR investigation are given in figure 9. It is often useful to generate conformational ensembles that are compatible with the experimental data, preferably from several complementary techniques, such as NMR, SAXS and smFRET (single-molecule Förster Resonance Energy Transfer). These ensemble, in addition to allowing visualization, can be useful to back-calculate ensemble properties.

**Fig. 9.**
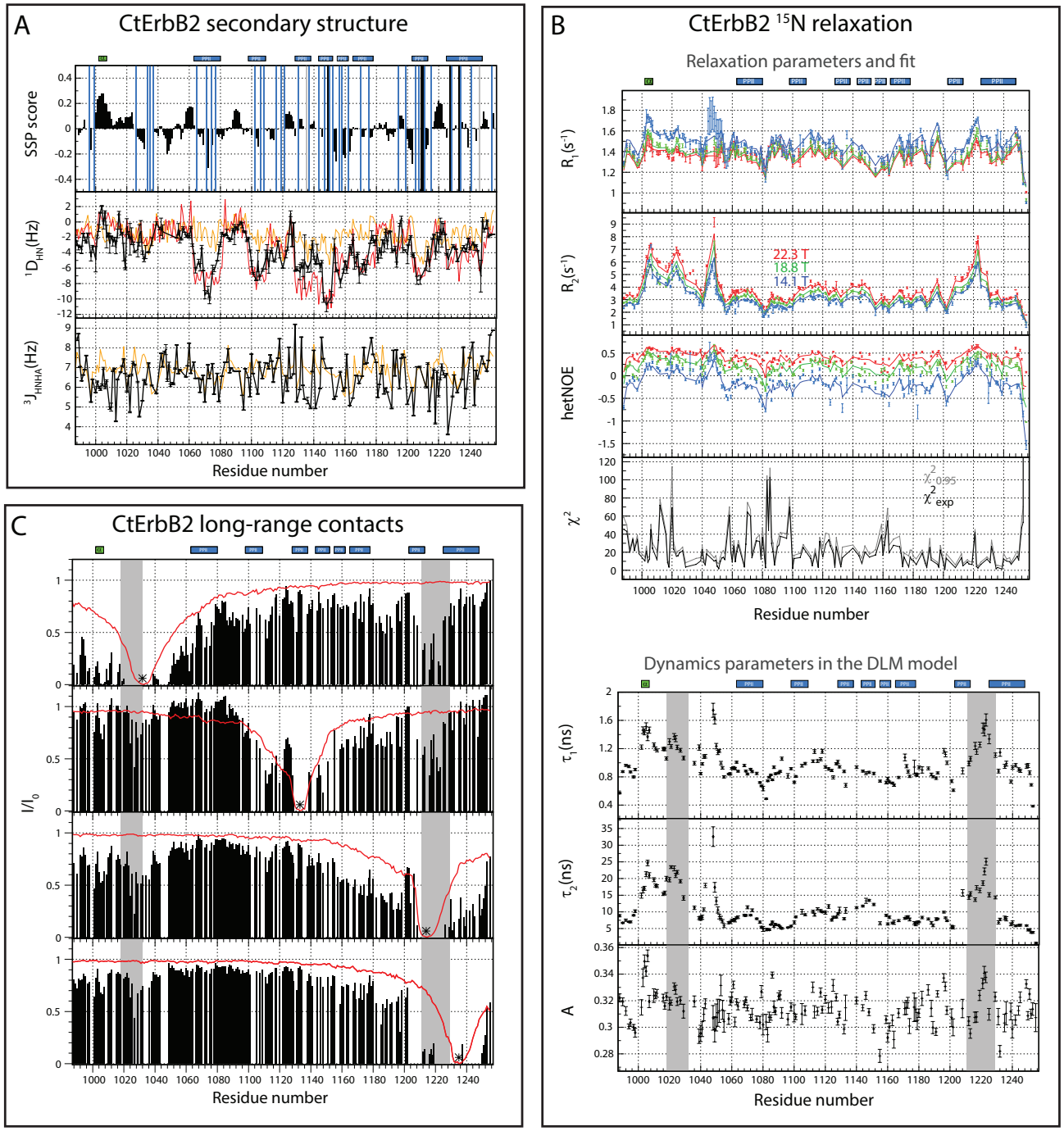
Results of the structural and dynamic investigation of CtErbB2 by NMR. Figure and caption reproduced with permission from [24]. Green box, *α*-helix; blue box, PPII helix. Gray area: zones of tertiary contact. **(A)** Top: SSP scores. Vertical bars represent the position of prolines. Blue bars: *trans* prolines (with small (¡10%) or no *cis* conformation detected); gray bars: prolines with a major population of *cis* isomer detected; black bars: prolines of unknown conformation. Middle: N-H residual dipolar couplings compared with Flexible Meccano calculations. Black: experimental, with error bars corresponding to the variation between two independent experiments; orange: calculated from a random coil Flexible Meccano ensemble (10,000 structures); red: calculated from a random-coil Flexible Meccano ensemble with the transient secondary structures presented above. Bottom: ^3^ *J_HNHA_*. Black: experimental, with error bars calculated from the noise level of the spectrum in CCPNMR; orange: calculated for a random coil. **(B)** Upper panel: experimental (points, with error bars from the CCPNMR fit) and recalculated (lines) ^15^N relaxation parameters of CtErbB2 at three magnetic fields using the DLM model described in the Materials and methods. *χ*^2^-values were calculated for experimental versus recalculated data (*χ*^2^_exp_) and for 95% lower *χ*^2^ Monte Carlo simulations versus recalculated data (*χ*^2^_0.95_). Lower panel: dynamics parameters of CtErbB2 determined from fitting ^15^N *R*_1_, ^15^N *R*_2_, and heteronuclear NOEs data at three magnetic fields to the DLM polymer model. Missing data correspond to prolines and weak, unassigned, or overlapping peaks. **(C)** PRE measurements for mutants C1133S, C1032S, (C1032S, C1133S, S1214C), and (C1032S, C1133S, S1235C) of CtErbB2. The paramagnetic probe, indicated by an asterisk, was attached to cysteine 1032, 1133, 1214, and 1235, respectively. The red line is the PRE values predicted for the ensemble generated by Flexible Meccano taking into account secondary structures.

To generate a conformational ensemble of CtErbB2, we used Flexible Meccano [22, 24]. Flexible Meccano uses residue-specific dihedral angles distribution restraints from a X-ray crystallography database and a minimization algorithm to generate a pool of random conformations of the protein of interest. If a structural bias (for example a secondary structure propensity) is given as input, corresponding dihedral restraints will be added. It also takes into account volume exclusion effects. We used Flexible Meccano to generate two ensembles:

- A random coil ensemble with no local or long-range constraints.
- An ensemble with secondary structure propensities derived from the experimental SSP scores and slightly adjusted to best fit the RDC data. In this ensemble, the *α*-helix was implemented between residues 15 and 20, with a 20% propensity. PPII helices were constrained using the dihedral angles (–78°, 149°), with propensities of 20% (residues 76-93, 178-191, 216-226 and 238-261), 30% (residues 111-122, 141-151 and 168-175) or 40% (residues 156-165).

We generated 10,000 conformations for each ensemble, after testing different numbers and verifying convergence.

ASTEROIDS [25] can be used to select sub-ensembles from a completely random one, rather than manually adjusting the propensities like we did here. PREs-derived information can be used to add long-range contacts, but additional information is needed to differentiate between a close but very transient contact and a stable, more distant one. The ensemble can be used to back-calculate parameters such as the radius of gyration, which can then be compared to SAXS-derived values (which includes a hydration layer that needs to be added to the Flexible Meccano ensemble) (See Note 14.

## 4 Notes

1. Some proteins can also be obtained using other expression systems such as insect or mammalian cells, or *cell-free* expression. For IDPs, which by definition don’t have folding problems in *E. Coli*, this is mostly useful to obtain proteins that are post-translational modified directly *in cell*.
2. The purification described here relies on an FPLC system such as an ÄKTA^TM^ system (Cytiva) for the IMAC and SEC steps. However, since denaturation is not an issue for IDPs, other protocols use reverse-phase HPLC. Both approches are efficient, and the choice will largely depend on the available instrumentation in your lab.
3. As necessary for all cytosolic proteins that contain free cysteines, we add a reducing agent to the purification buffers to avoid forming disulfide bonds. We chose TCEP (Tris(2-carboxyéthyl)phosphine) for its high stability, but one should be careful about it lowering the pH when adding it to a buffer. TCEP should always be added fresh, like for all reducing agents.
4. The addition of protease inhibitors during the lysis step is crucial due to the high accessibility of IDPs to proteases present in the lysate.
5. The choice of tube is particularly important when using cryoprobes, as samples containing salt can benefit from the use of 3 mm tubes.
6. It is to be remembered that IDPs display SDS-PAGE bands that are higher than expected for their molecular weight, because of modified SDS binding and SDS-protein complex conformation [8]. In our case, CtErbB2 SDS-PAGE apparent molecular weight is about 45 kDa, while its calculated one is 28 kDa (see figure 1). A similar effect is noticed in SEC chromatograms of IDPs, there solely due to extended conformations.
7. It is important to always keep CtErbB2 samples at 4 °C, especially before the end of purification, to avoid proteolysis as much as possible. It is not completely preventable, and one can see the corresponding degradation bands below the expected one on SDS-PAGE gels (see figure 1). Degradation is slowed down when the purification is complete, but still observable progressively over the course of NMR experiments at 25 °C with protease inhibitors cocktails, as seen from the intense peaks usually appearing in the low proton, high nitrogen chemical shift region of the HSQCs.
8. To use the Ni-NTA resin: at the step were the protein is added to the resin, close the bottom of the column and gently mix so that the contact between the protein and resin is maximum. Avoid the use of pipette for this step, as it can damage the resin to pipette up and down. Collect the flow-through from the gravity column, together with the flow-through after 2 washes with buffer A. It contains the cleaved protein, while the protease, cleaved tag and uncleaved construct stay bound to the beads. Run a gel on both the flow-through and the resin to check that this is the case. The resin can then be cleaned using buffer B and regenerated a few times using the manufactuer’s recommendations.
9. The NMR parameters proposed here are those optimized for CtErbB2. They will depend on the size and concentration of the protein being studied, as well as on the quality of the NMR probe and the spectrometer’s magnetic field, and should thus be optimized for each specific case.
10. Even when using HADAMAC to analyze intrinsically disordered proteins (IDPs), where the amino acid residue chemical shifts in the polypeptide chain closely resemble those of free amino acids, slight variations in scalar coupling constants and pulse imperfections can lead to residual peaks detected in the “wrong” HADAMAC subspectrum. This behavior is illustrated in Figure 3B and G, where some *i* − 1 alanine peaks (purple) are also present in the *i* − 1 “Rest” subgroup (green). Therefore, the peak with the higher intensity should be assigned as the correct one.
11. Other tools to calculate secondary chemical shift and secondary structure propensities in the case of IDPs can be found on the web, for example: https://www.jku.at/en/institute-of-biochemistry/protein-nmrorg/ [20, 21])
12. These dry cylinders can be stored at room temperature for several months before use.
13. 13. It is important in these experiments to confirm that the identified transient contacts are not induced by interactions between the MTSL probe and the protein. This can be assessed from SAXS experiments on the mutants with and without MTSL (reduced).
14. 14. For further details about conformational ensemble generation, which is not the focus of this article, one can read the recent review by Milles and colleagues [36].

## Acknowledgements

The authors thank Nadine Assrir for designing the CtErbB2 plasmid and developing the protocol for the production and purification of CtErbB2. The authors also thank Ewen Lescop for his help with the HADAMAC sequence implementation.

Financial support from the IR INFRANALYTICS FR2054 for conducting the research is gratefully acknowledged.This work was also supported by the French Infrastructure for Integrated Structural Biology (FRISBI) ANR-10-INBS-0005

## Competing Interests

The results presented on CtErbB2 were funded by the ANR grant ERBB2CTER (ANR-13-BSV8-0016).

LP was supported for the work on CtErbB2 by a doctoral fellowship from ED209 of Université Paris-Sud (now ED569, Université Paris-Saclay).

The funders had no role in the design of the study; in the collection, analyses, or interpretation of data; in the writing of the manuscript; or in the decision to publish the results. A CC-BY public copyright license has been applied by the authors to the present document and will be applied to all subsequent versions up to the author accepted manuscript arising from this submission, in accordance with the grant’s open access conditions.

The authors have no conflicts of interest to declare that are relevant to the content of this chapter.

## Notes

### Competing Interest Statement

The authors have declared no competing interest.

